# PD-1 blockade differentially affects T cell mediated inflammation and antibody responses across mouse models

**DOI:** 10.64898/2026.11.29.769979

**Authors:** Xingxing Zhu, Yanfeng Li, Zhiqiang Zhang, Haram Kim, Hsin-Jung Joyce Wu, Haidong Dong, Hu Zeng

**Affiliations:** Division of Rheumatology, Department of Medicine, Mayo Clinic, Rochester, Minnesota; Divison of Rheumatology and Immunology, Department of Internal Medicine, The Ohio State University Wexner Medical Center, Columbus, Ohio; Department of Urology, Mayo Clinic, Rochester, Minnesota; Department of Immunology, Mayo Clinic, Rochester, Minnesota

## Abstract

One major hurdle of mechanistic studies on immune related-adverse events (irAE) is the lack of reliable mouse models, particularly for systemic autoimmune manifestations. The reasons underlying the failure of mouse irAE models remain uncertain. Humanized mouse models were developed to enable testing of clinically relevant immune checkpoint inhibitors (ICIs) and to better recapitulate the therapeutic responses or toxicities observed in patients. We investigated how ICI may impact systemic autoimmunity using a humanized PD-1/PD-L1 mouse model. Three disease models were used, including bm12 transfer-induced chronic graft-versus-host disease (GvHD) model, antigen induced arthritis (AIA), and K/BxN serum transfer arthritis. Surprisingly, clinically used ICIs did not exacerbate arthritis in either the AIA or K/BxN serum-transfer model. In contrast, PD-1 blockade reduced autoantibody production in bm12 transfer-induced GvHD model and modestly suppressed antigen-specific antibody responses following NP-OVA immunization, while exacerbating T cell-mediated colitis. These findings demonstrate that PD-1 pathway blockade can have divergent effects on cellular and humoral immunity and underscore the need for irAE models matched to the pathogenic mechanisms observed in patients.

## Introduction

Despite the clinical significance of immune-related adverse events (irAEs), our mechanistic understanding of these therapy-induced autoimmune syndromes remains limited. One major impediment is the lack of mouse models that faithfully recapitulate systemic autoimmune irAEs, such as inflammatory arthritis. The reasons for such failures are unclear. One possible contributor may be that several clinically relevant immune checkpoint inhibitors (ICIs), including pembrolizumab, do not cross-react with mouse PD-1, thereby restricting mechanistic studies in conventional mouse models. To address this, we generated humanized PD-1/PD-L1 mice that enables head-to-head comparison of clinically relevant ICIs in murine tumor models^1^. Here, we sought to determine whether these humanized mice could be used to model systemic autoimmune irAEs.

Another unresolved question concerns the impact of PD-1 blockade on humoral immunity. Autoantibody production is a dominant driver of many autoimmune diseases. However, clinical and genetic studies suggest that PD-1 signaling may play complex roles in B cell responses. Vaccination studies indicated that PD-1/PD-L1 inhibition does not substantially alter the titers of anti-SARS-CoV2 antibodies following COVID-19 vaccination^2–5^ but may impair the quality of influenza-specific antibodies following influenza vaccination^6^. Reduced autoantibody profiles have been observed in patients treated with anti-PD-1/PD-L1 compared to anti-CTL-4 therapy^7^. Moreover, human PD-1 deficiency is associated with diminished memory B cell formation and reduced microbe-specific antibody production^8^. Consistently with this, studies on irAE patients from our group and others demonstrated that multiple irAEs, including inflammatory arthritis irAEs, are not associated with significantly increased autoantibody signatures^9,10^. Together, these findings raise the possibility that PD-1/PD-L1 blockade may not uniformly enhance humoral immunity and could, in some contexts, attenuate antibody responses.

Leveraging our humanized PD-1/PD-L1 mice, we evaluated the effects of pembrolizumab or atezolizumab across three different systemic autoimmune models: bm12 transfer-induced chronic graft-versus-host disease (GvHD) model, antigen induced arthritis (AIA), and K/BxN serum induced arthritis. Unexpectedly, PD-1 or PD-L1 blockade did not exacerbate disease in any of these models. Instead, these biologics reduced autoantibody production. Furthermore, PD-1/PD-L1 blockade suppressed peptide immunization-induced antibody responses while enhancing T cell mediated intestinal inflammation. These findings suggest a context-dependent dissociation between humoral and T cell-mediated responses to PD-1/PD-L1 blockade and highlight limitations of humanized PD-1/PD-L1 mice for modeling systemic autoimmune irAEs.

## Materials and Methods

### Mice

HuPD-1 and HuPD-L1 mice on C57BL/6 background were described previously^11^. HuPD-1 and HuPD-L1 mice were bred to generate HuPD-H1 mice, which harbors both humanized PD-1 and PD-L1. CD45.1^+^ (RRID: IMSR_JAX:002014), C57BL/6J (RRID:IMSR_JAX:000664) and B6(C)-H2-Ab1^bm12^/KhEgJ (bm12, RRID: IMSR_JAX:001162) mice were purchased from the Jackson Laboratory. Mice were bred and maintained in a specific pathogen–free facility in the Department of Comparative Medicine of the Mayo Clinic. The mice of either sex were used between 8 and 16 weeks old. All animal protocols (A00003354-18-R23) were approved by the Institutional Animal Care and Use Committees of the Mayo Clinic Rochester.

### The bm12 transfer-induced chronic graft versus host disease (GvHD) model

Mice at 8-16 weeks old were subjected to bm12 transfer-induced GvHD model following previously published protocol ^12^. Briefly, CD4^+^ T cells were purified from the spleen of HuPD-H1 mice, and 7.5 million purified CD4^+^ T cells were intraperitoneally injected into sex matched bm12 mice. Sera were collected at indicated time points to measure anti-double-stranded DNA or anti-chromatin autoantibodies, spleen or mesenteric lymph node (mLN) were analyzed.

### 4-hydroxy-3-nitrophenylacetyl (NP)-ovalbumin (OVA) hapten immunization model

For NP-OVA immunization experiments, antigen for immunization was prepared by mixing NP23-OVA (23 molecules of NP linked to OVA; Biosearch Technologies), 10% KAL(SO4)2 dissolved in PBS at a ratio of 1:1, in the presence of LPS (Escherichia coli strain 055: B5; Sigma) at pH 7. Mice were immunized intraperitoneally (100 μg NP-OVA and 10 μg LPS) for analysis of NP-specific antibody response. Ten days after immunization, sera and spleens were collected from the mice.

### Antigen-induced arthritis (AIA) model

At 21 days before arthritis induction, mice were subcutaneously injected with 100 μg mBSA (Sigma, Germany), emulsified in complete Freund’s adjuvant (Sigma). Fourteen days before arthritis induction, mice were subcutaneously injected with 100 μg mBSA, emulsified in incomplete Freund’s adjuvant (Sigma). In parallel to each immunization step, 200 ng of Bordetella pertussis toxin (PTx, Sigma) were given intraperitoneally. Arthritis was induced by intra-articular injection of 100 μg mBSA in 25 μl phosphate-buffered saline (PBS) into the right knee joint cavity. At the same time, an equal volume of PBS was injected in the left knee joint of the same mouse. Arthritis severity was monitored by measurement of lateral joint diameter using a vernier. H&E staining was performed in femur-tibial joints, the synovitis was evaluated by independent researchers according to the previous study and average score was shown^13^.

### K/BxN serum-transfer induced arthritis

The K/BxN serum-transfer arthritis model has been previously described^14^. Briefly, K/BxN mice were generated by crossing KRN TCR-transgenic mice with NOD mice expressing the MHC class II molecule I-Aᵍ⁷. Blood was collected via cardiac puncture from 5–7-week-old K/BxN mice with established spontaneous arthritis. Blood was allowed to clot at 4°C for at least 2 h, and serum was separated by centrifugation at 10,000 × g for 10 min at 4°C. Serum from multiple donor mice of both sexes was pooled, aliquoted, and stored at −80°C until use. The arthritis was induced according to the published protocol^15^. Briefly, HuPD-H1 mice were injected with pooled serum (50 μl, i.p.) on days 0 and 2. The development of arthritis was assessed daily and the severity of arthritis was scored in a blinded fashion for each paw on a 4-point scale, in which 0 = normal appearance, 1 = if there is only redness of the bottom of the footpad, 2 = if there is visible thickening of the paw, 3 = if the swelling of the ankle is sufficient to make the ankle equal to or greater in width than the mid footpad, 4 = if there is swelling of at least one digit. The scores of all four paws were added for a composite score. Meanwhile, the lateral joint diameter was measured using a vernier. Mice were sacrificed on day 12, sera, blood and spleen were collected for analysis.

### T-Cell Transfer Colitis Model

Naive CD4 T cells were purified from the spleen of HuPD-H1 mice according to the instructions (130-104-453, Miltenyi Biotec). The purity was confirmed by staining for CD45RB, CD25, CD4, and cell purity > 95% was used in the experiment. 5×10^5^ CD4^+^CD25^-^CD45RB^+^ naïve T cells were intraperitoneally injected into *Rag1*^−/−^ receipt mice. Mice were given 200 μg Pembrolizumab or IgG4 isotype control intraperitoneally once every 4 days. Mice were weighed every week and analyzed on Day 35 after T cell transfer.

### ELISA

For detecting NP-specific antibodies in sera, wells were coated with 1 μg/mL NP23-BSA or NP2-BSA in coating buffer (Bicarbonate-carbonate buffer, pH 9.6) overnight. For detecting anti-dsDNA antibodies, plates were coated with 2 μg/mL dsDNA in PBS overnight. For detecting anti-chromatin IgG antibody in sera, plates were coated with 2 μg/mL histone (sigma) in coating buffer overnight. For detecting anti-mBSA antibody in sera, plates were coated with 5 μg/mL mBSA in PBS overnight. Plates were washed twice with washing buffer (0.05% Tween 20 in PBS), blocked with 5% blocking protein (BioRad) at 37 °C for 1 h, washed twice, and incubated with indicated sera samples at 37 °C for 1.5 h. Horseradish peroxidase (HRP)-conjugated secondary antibodies: Anti-mouse IgG, anti-mouse IgG1, anti-mouse IgG2b, anti-mouse IgG2c, and anti-mouse IgG3 (all from SouthernBiotech), or anti-mouse IgM (Bethyl laboratories) were developed at 37 °C for 1 h after washing with a buffer for six times. The reaction was further developed with tetramethylbenzidine (TMB), then stopped by 2N H_2_SO_4_, and read at 450 nm.

### Flow cytometry

For analysis of surface markers, cells were stained in phosphate buffered saline (PBS) containing 1% (w/v) bovine serum albumin (BSA) with indicated antibodies. The following antibodies were used: anti-B220 (RA3-6B2, 1:300), anti-TCRβ (H57-597,1:300), anti-IgG1 (RMG1-1, 1:200), anti-CD25 (PC61, 1:300), anti-CD4 (RM4-5, 1:300), anti-CD8b (YTS156.7.7, 1:300), anti-CD138 (281-2, 1:300), anti-GL7 (GL7,1:300), anti-CD278 (C398.4A, 1:200), anti-PD-1 (J43, 1:400), anti-CD86 (GL-1, 1:300), anti-CD38 (90, 1:200), anti-CD44 (IM7, 1:300), anti-CD11c (N418, 1:200), anti-CCR2 (SA203G11, 1:400), anti-Ly6C (HK1.4, 1:500), anti-Siglec F (S17007L, 1:200), anti-CD45 (S18009F, 1:300), anti-CD11b (M1/70, 1:300), anti-Ly6G (1A8, 1:300), anti-human CD279 (EH12.2H7, 1:100), anti-human CD274 (29E.2A3, 1:100) were all from Biolegend. Anti-CD184 (2B11, 1:100) was purchased from Thermo Fisher Scientific. Anti-CD62L (MEL-14, 1:400) was from Cytek Biosciences. Anti-CD95 (Jo2,1:300) was obtained from BD Biosciences. CXCR5 was stained with biotinylated anti-CXCR5 (2G8, 1:100) and streptavidin-conjugated PE (both from BD Biosciences, 1:200) to enhance the signal. Intracellular Foxp3 (FJK-16s, 1:100) and Ki-67 (SolA15, Thermo Fisher Scientific, 1:500) were analyzed in cells fixed and permeabilized with True-Nuclear™ Transcription Factor Buffer Set according to the manufacturer’s instructions (Biolegend).

## Results

### Pembrolizumab treatment exacerbates weight loss in T cell transfer colitis model, but does not significantly affect the development of arthritis in antigen induced arthritis (AIA) mouse model

In our previous work, we reported that cancer patients received immune checkpoint inhibition therapy could develop rheumatic irAEs and most of them were inflammatory arthritis (IA-irAE)^10^. To investigate the effects of FDA-approved monoclonal antibodies targeting PD-1 and PD-L1 in mice, we used the humanized PD-1/PD-L1 (HuPD-H1) mouse model in which the extracellular domains of mouse PD-1 and PD-L1 were replaced with the corresponding human exons. We have extensively characterized and validated this mouse model in cancer immunotherapy models^11,16^. We first tested whether pembrolizumab (Keytruda) would promote T cell driven colitis using a classic T cell transfer colitis model by adoptively transferring CD4^+^CD45RB^+^ T cells from HuPD-H1 mice into *Rag1*^-/-^ mice. Consistent with previous publications^17,18^, we found that pembrolizumab treatment led to significantly increased weight loss and shortened colon length following the T cell transfer, indicating that PD-1 blockade worsens T cell mediated colitis (Fig. S1A, B). To study how blocking PD-1 signaling impacts arthritis pathogenesis, we administered pembrolizumab or isotype control during arthritis induction in a methylated BSA (mBSA) antigen induced arthritis (AIA) model in HuPD-H1 mice as described in Fig. 1A. Compared to the isotype control treatment, pembrolizumab treatment did not significantly change the knee width of the mice (Fig. 1B), the pathology of femur-tibial joint (Fig. S1C), the frequency of B220^+^ B cells, CD4^+^ T cells or CD8^+^ T cells in both spleen (Fig. S1D, E) and inguinal lymph nodes (iLN) (Fig. S1F,G). However, it elevated the frequency of both CD44^+^CD4^+^ T cells (Fig. 1C) and CD44^+^CD8^+^ T cells (Fig. 1D) only in the spleen, but not iLN (Fig. S1H, I). Intriguingly, pembrolizumab also increased the frequency of FOXP3^+^ Treg cells in both spleen (Fig. 1E, S1J) and iLN (Fig. S1K, L). Ki67 expression was trending higher in CD4^+^ and CD8^+^ T cells in both spleen (Fig. 1F, G) and iLN (Fig. S1M, N) from pembrolizumab treated mice, especially for CD8^+^ T cells in spleen. Further data showed that pembrolizumab treatment did not significantly alter humoral immune responses including the frequency of CD38^-^Fas^+^GC B cells (Fig. 1H, S1O), CD138^+^ cells (Fig. 1J, S1P), CXCR5^+^ICOS^+^CD4^+^ follicular helper T (Tfh) cells (Fig. 1K, S1Q) or the ratio of dark zone (DZ) GCB cells to light zone (LZ) GCB cells (Fig. 1I, S1R). However, pembrolizumab significantly increased ICOS^+^CXCR5^+^FOXP3^+^CD4^+^ follicular regulatory T (Tfr) cells in both spleen (Fig. S1S) and iLN (Fig. S1T) consistent with the previous observation^19,20^. Meanwhile, serum anti-mBSA specific antibody titers were not significantly affected by pembrolizumab treatment (Fig. 1L). Overall, our findings indicate that pembrolizumab increases CD44 expression on CD4^+^ and CD8^+^ T cells and raises Treg cell frequencies, but has no apparent effect on humoral immune responses and does not significantly alter arthritis development in the mouse AIA model.

**Figure 1.**
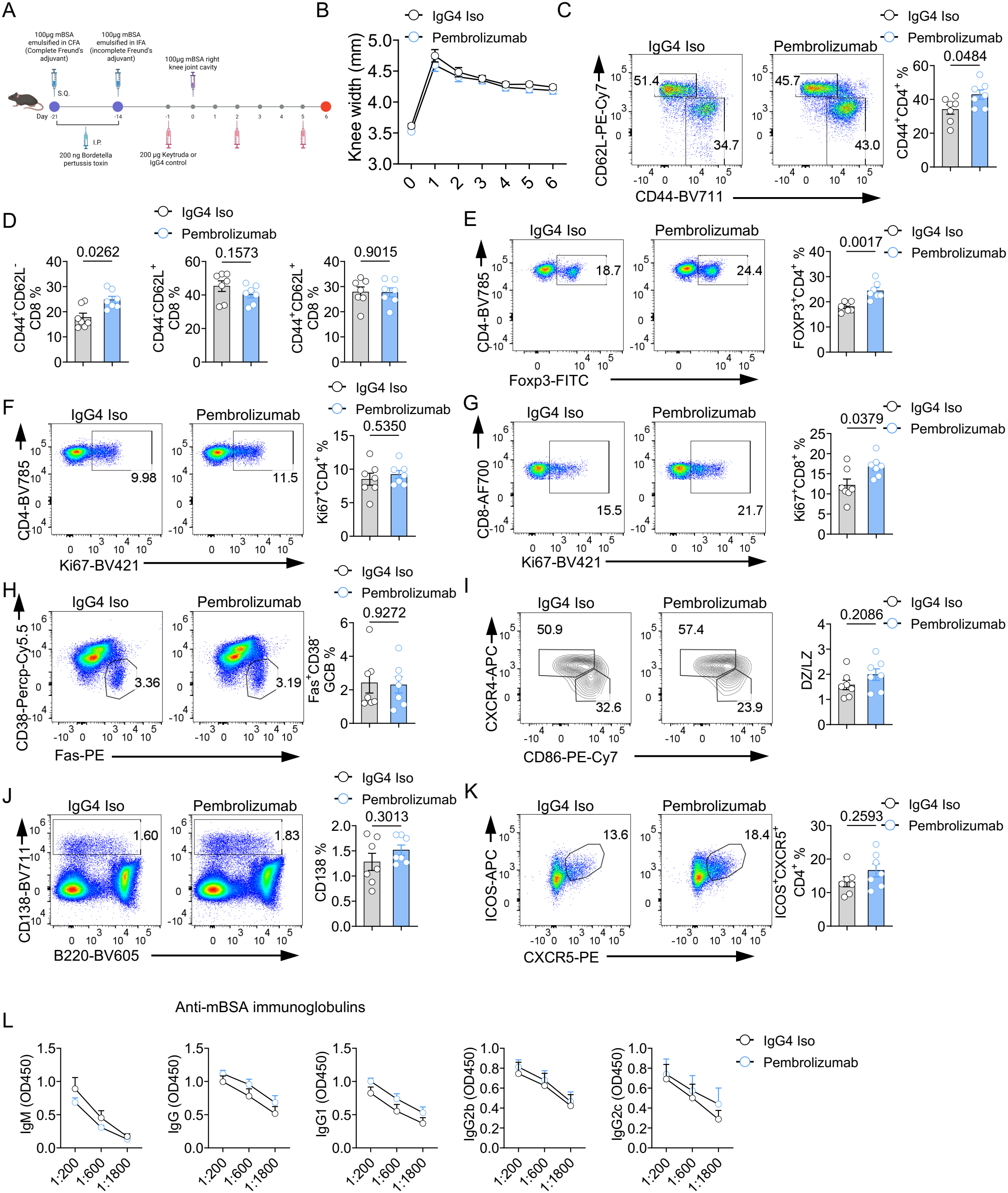
Pembrolizumab treatment does not significantly impact the development of arthritis in antigen-induced arthritis (AIA) mouse model. (A) Scheme for how AIA model was induced and how pembrolizumab was administered. (B) kinetics of the knee width were measured. (C) representative flow plot of CD44 and CD62L expression from the spleen of the mice. Right, summary of CD44^+^CD62L^−^ CD4^+^ T cells. (D) Summaries of the percentage of CD44^−^CD62L^+^CD8^+^, CD44^+^CD62L^+^CD8^+^ and CD44^+^CD62L^−^CD8^+^ T cells from the spleen of indicated group. (E) Representative flow plot of Treg cells (FOXP3^+^CD4^+^ T cells) and the summary of the percentage of Treg cells on the right. Ki67 expression was measured in CD4 (F) and CD8 (G) T cells. (H) Representative flow plot of germinal center B cells (GCBs, CD38^−^Fas^+^), and summary of the GCBs on the right. (I) DZ (CD86^lo^CXCR4^hi^) and LZ (CD86^hi^CXCR4^lo^) were analyzed in GCBs, the ratio of DZ to LZ was summarized on the right. (J) Representative flow plot of CD138^+^ cells, and the percentage of CD138^+^ cells was summarized on the right. (K) Representative flow plot of Tfh cells (ICOS^+^CXCR5^+^CD4^+^ T cells). Right: summary of the percentage of Tfh cells. (L) anti-mBSA antibody titer was measured in the sera from the indicated group of mice. Data in graphs represent mean ± SEM. Student’s t-test was used.

### Blockade of PD-1 or PD-L1 in HuPD-H1 did not significantly impact the development of arthritis in K/BxN serum induced arthritis (STIA) model

In addition to T cells, PD-1 and PD-L1 expression on myeloid cells also play critical roles in cancer immunotherapy^21–23^. K/BxN serum transfer induced arthritis (STIA) model is a classic arthritis model that is independent of host adaptive immune system, but dependent on the effector functions of anti-glucose-6-phosphate isomerase (GPI) autoantibody and the innate immune system^24,25^. We injected 50 μl KBxN serum into HuPD-H1 mice and administered pembrolizumab or atezolizumab, or indicated isotype control antibodies every 3 days from day 1 (Fig. S2A), and ankle width and clinic scores were measured daily. Our data showed that neither pembrolizumab (Fig. 2A) nor atezolizumab (Fig. 2B) treatment had a significant impact on the ankle thickening and clinic scores compared to the indicated control. Since it is a model of arthritis driven by the activation of innate immune cells^26,27^, we examined the innate immune cells in spleen, blood and iLN according to the indicated gating strategy (Fig. S2B). Our data showed that pembrolizumab or atezolizumab treatment did not significantly change the frequencies of CD38^+^CD11c^+^ or CD38^-^CD11c^+^ myeloid cells in the spleen (Fig. 2C, D), blood (Fig. S2C, D, E, F) or iLN (Fig. S2G, I, J) except that pembrolizumab significantly increased CD38^-^CD11c^+^ myeloid cells in iLN (Fig. S2H). Furthermore, we noticed a tissue or target dependent changes of CCR2^hi^Ly6C^hi^ inflammatory monocytes. Specifically, pembrolizumab increased the frequency of CCR2^hi^Ly6C^hi^ inflammatory monocytes in spleen (Fig. 2E) and iLN (Fig. S2M), while atezolizumab increased it only in blood (Fig. S2L).

**Figure 2.**
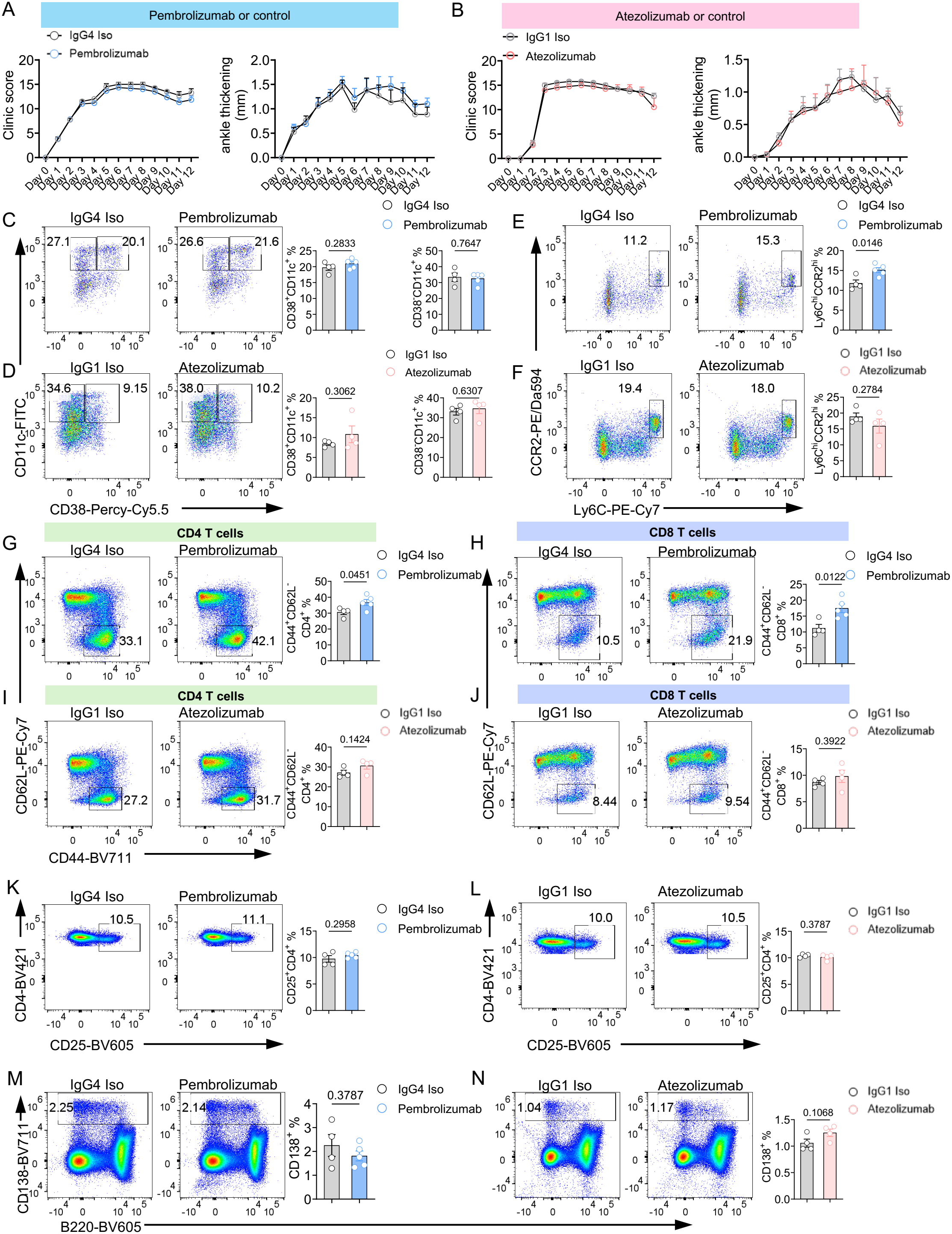
Blockade of PD-1/PD-L1 in HuPD-H1 does not significantly affect the development of arthritis in KBxN serum induced arthritis (STIA) model. Clinic score, mentioned in the methods, and ankle thickening were measured on the STIA mice either treated with pembrolizumab (A) or atezolizumab (B). Representative flow plot of CD38 and CD11c expression in CD45^+^CD11b^+^Ly6G^−^Siglec F^−^ cells either treated with pembrolizumab (C) or atezolizumab (D) and the percentages of CD38^+^CD11c^+^ and CD38^−^CD11c^+^ from each group were summarized on the right. Representative flow plot of Ly6C and CCR2 expression in CD45^+^CD11b^+^Ly6G^−^Siglec F^−^ cells either treated with pembrolizumab (E) or atezolizumab (F) and the percentage of Ly6C^hi^CCR2^hi^ from each group were summarized on the right. Representative flow plot of CD44 and CD62L expression on CD4^+^ T cells from pembrolizumab (G) or atezolizumab (I), and the frequency of CD44^+^CD62L^−^CD4^+^ T cells was summarized on the right. Representative flow plot of CD44 and CD62L expression on CD8^+^ T cells from pembrolizumab (H) or atezolizumab (J), and the frequency of CD44^+^CD62L^−^CD8^+^ T cells was summarized on the right. Representative flow plot of CD25 and CD4 expression treated either pembrolizumab (K) or atezolizumab (L), and the percentage of CD25^+^CD4^+^ T cells was summarized on the right. Representative flow plot of CD138 expression from pembrolizumab (M) or atezolizumab (N), and the frequency of CD138^+^ cells was summarized on the right. Data in graphs represent mean ± SEM. Student’s t-test was used.

We found that our anti-PD-1 antibody (clone EH12.2H7) likely competed with pembrolizumab for binding with human PD-1, consistent with previous publications^28,29^ (Fig. S2O). Thus, loss of PD-1 staining following pembrolizumab treatment was indicative of target engagement. Pembrolizumab treatment decreased the staining of human PD-1 on CD4^+^ and CD8^+^ T cells in spleen (Fig. S2P) and blood (Fig. S2Q). Pembrolizumab treatment significantly increased CD44 expression on CD4^+^ and CD8^+^ T cells in the spleen (Fig. 2G, H), but not iLN (Fig. S2R, S). In contrast, atezolizumab had no obvious effect on CD44 expression on either CD4^+^ or CD8^+^ T cells from spleen (Fig. 2I, J) and iLN (Fig. S2T, U). Meanwhile, pembrolizumab or atezolizumab did not change the frequency of CD25^+^CD4^+^ cells in the spleen (Fig. 2K, L) and iLN (Fig. S2V, W). Additionally, pembrolizumab or atezolizumab showed no effect on the frequencies of CD138^+^ cells. In summary, our data indicate that even though pembrolizumab or atezolizumab can increase the frequency of CCR2^hi^Ly6C^hi^ inflammatory monocytes or CD44 levels on T cells, they do not affect the development of arthritis in the STIA mouse model.

### Blockade of PD-1 in HuPD-H1 mice significantly attenuates B cell responses in bm12 transfer-induced graft-versus-host disease (GvHD) model

To investigate the effect of blocking PD-1 signaling on non-arthritis autoimmune settings, we adopted the bm12 transfer-induced graft-versus-host disease (GVHD) model, in which donor CD4^+^ T cells interact with host B cells to produce autoantibodies and subsequent autoimmunity ^30^. We transferred purified CD4^+^ T cells from HuPD-H1 mice into bm12 mice, and administered pembrolizumab or isotype control once every 4 days till day 56 (Fig. 3A). Surprisingly, pembrolizumab treatment significantly decreased the frequencies of Fas^+^GL7^+^ GCB cells (Fig. 3B, D) and IgG1 in GCB cells (Fig. 3C, E) in both spleen and mesenteric lymph node (mLN). It also reduced the frequencies of CD138^+^ plasma or plasmablast cells in both spleen (Fig. 3F) and mLN (Fig. 3G), as well as IgG1 expression on CD138^+^ cells (Fig. 3H, I). CD4^+^ T cells in the recipient mice were a mixture of donor and recipient derived cells. Overall, Tfh cells only showed a trend of reduction in spleen, while no change was observed in mLN after pembrolizumab treatment (Fig. S3A, B3J, K). Pembrolizumab led to a significant decrease of FOXP3^+^CD4^+^ Treg cells in spleen (Fig. S3C), while the frequency of Ki67 in CD4^+^ and CD8^+^ T cells remained intact (Fig. S3D, E). Consistent with the changes of humoral immune response, anti-dsDNA (Fig. 3J) and anti-chromatin (Fig. 3K) autoantibody levels in the sera significantly reduced after pembrolizumab treatment, while rheumatoid factor (RF) (Fig. S3F), blood urea nitrogen (BUN) (Fig. S3G) and creatinine (Fig. S3H) levels showed no significant changes in pembrolizumab treated group. In sum, our results indicate that pembrolizumab treatment lowers the humoral immune response in the bm12 transfer-induced GvHD model.

**Figure 3.**
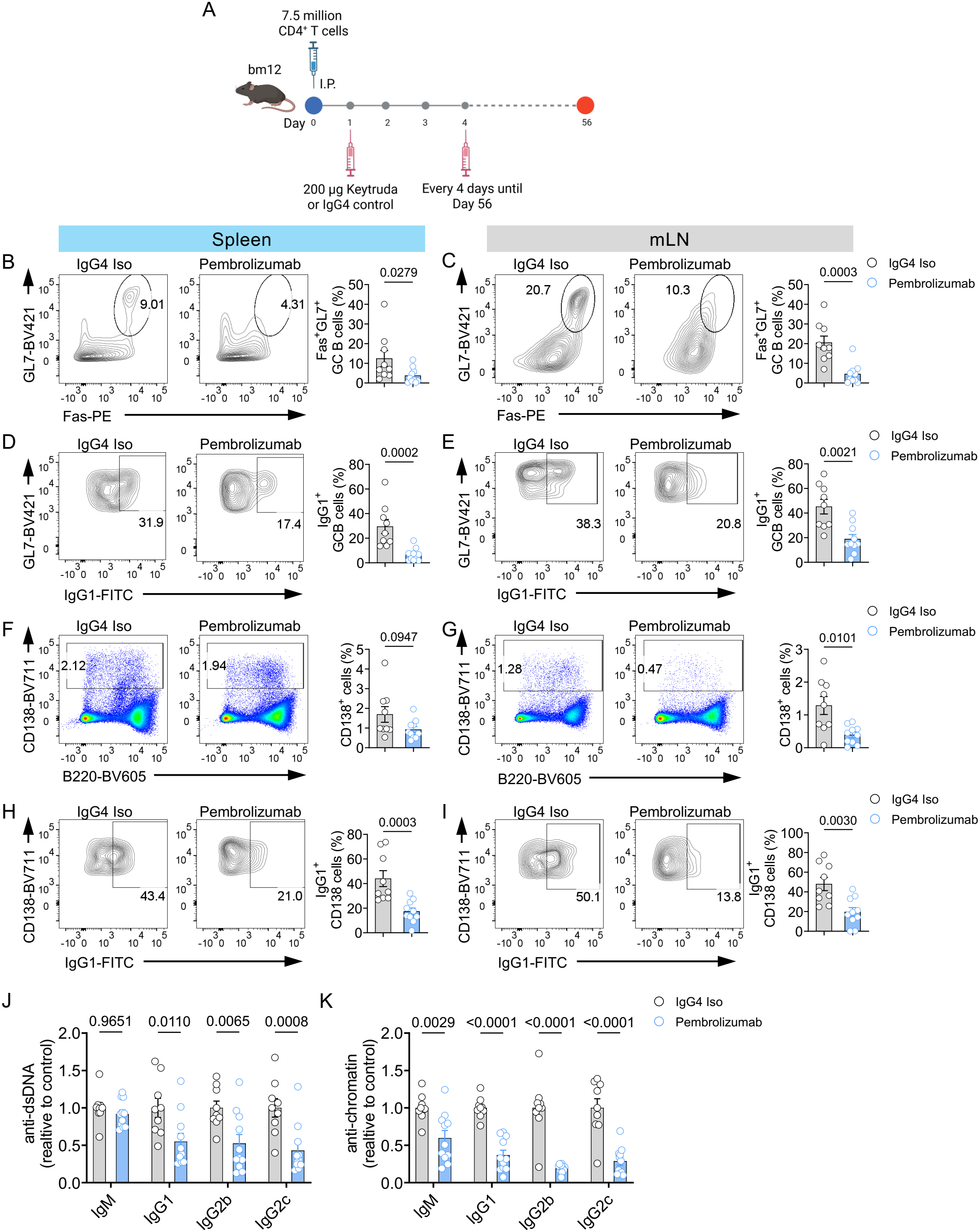
Blockade of PD-1 in HuPD-H1 mice significantly attenuates B cell response in bm12 transfer-induced graft-versus-host disease (GvHD) model. (A) The scheme for induction of GvHD model and administration of pembrolizumab or IgG4 isotype control. Representative flow plot of Fas and GL7 expression from spleen (B) or mesenteric lymph node (mLN, C), and the frequency of Fas^+^GL7^+^ GCBs was summarized on the right. IgG1 expression on the GCBs was examined in spleen (D) and mLN (E), and the frequency of IgG1^+^ GCB cells was summarized on the right. CD138 expression from spleen (F) and mLN (G) was examined, and the frequency of CD138^+^ cells was summarized on the right. Representative flow plot of IgG1 expression on CD138^+^ cells from spleen (H) or mLN (I), and the frequency of IgG1^+^CD138^+^ cells was summarized on the right. ELISA was implemented to measure the levels of anti-dsDNA antibody (L) and anti-chromatin antibody (M) in the sera from pembrolizumab or IgG4 isotype-control treated mice. Data in graphs represent mean ± SEM. Two-way ANOVA was used in L and M, otherwise, student’s t-test was used.

### PD-L1 blockade has limited effects on humoral responses in bm12 transfer-induced GvHD model

We further investigate the effect of PD-L1 blockade on bm12 transfer-induced GvHD. In contrast to PD-1 blockade, atezolizumab had no obvious effect on humoral immune response including the frequency of Fas^+^GL7^+^ GCB cells (Fig. 4A), IgG1 in GCB cells (Fig. 4B), CD138^+^ cells (Fig. 4C), IgG1 on CD138^+^ cells (Fig. 4D) or CXCR5^+^PD-1^+^CD4^+^ Tfh cells (Fig. S4A). Atezolizumab also did not affect FOXP3^+^CD4^+^ Treg cells (Fig. S4B), expression of CD44 and CD62L on both CD4^+^ and CD8^+^ T cells (Fig. S4C, D), or the frequency of Ki67 in CD4^+^ and CD8^+^ T cells (Fig. S4E, F). However, we observed a trend of decreasing serum anti-dsDNA and anti-chromatin autoantibody levels after atezolizumab treatment (Fig. 4E, F). Overall, our data suggest that atezolizumab may have a limited effect on humoral immunity in the bm12 transfer-induced GvHD model.

**Figure 4.**
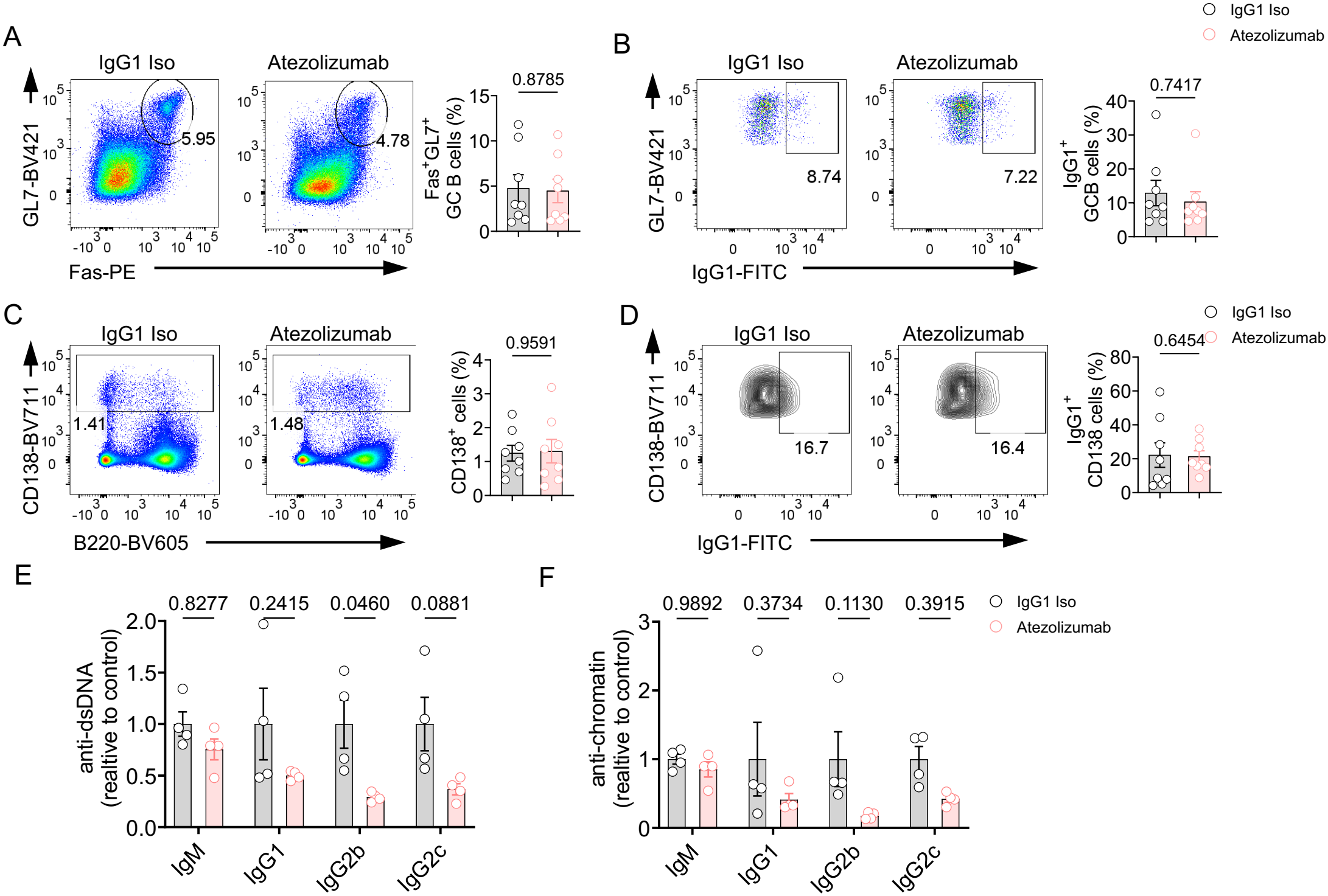
PD-L1 blockade has limited effects on B cell responses in bm12 transfer-induced GvHD model. (A) Representative flow plot of Fas and GL7 expression from spleen, and the frequency of Fas^+^GL7^+^ GCBs was summarized on the right. (B) IgG1 expression on the GCBs was examined in spleen, and the frequency of IgG1^+^ GCB cells was summarized on the right. (C) CD138 expression from spleen was examined, and the frequency of CD138^+^ cells was summarized on the right. (D) Representative flow plot of IgG1 expression on CD138^+^ cells from spleen, and the frequency of IgG1^+^CD138^+^ cells was summarized on the right. (E). ELISA was implemented to measure the levels of anti-dsDNA antibody (G), and anti-chromatin antibody (H) in the sera from Atezolizumab or IgG1 isotype-control treated mice. Data in graphs represent mean ± SEM. Two-way ANOVA was used in G and H, otherwise, student’s t-test was used.

### Blockade of PD-1 trends to reduce the immune response in NP-OVA immunization model

To investigate how PD-1 blockade may affect immune responses in a non-autoimmune setting, we used a model antigen, NP-OVA, immunization model. Our data showed that pembrolizumab treatment did not change the frequency of Fas^+^GL7^+^ GCB cells (Fig. 5A), NP antigen specific IgG1^+^ GCB cells (Fig. 5B), CD138^+^ cells (Fig. 5C), IgG1^+^CD138^+^ cells (Fig. 5D), CXCR5^+^ICOS^+^CD4^+^ Tfh cells (Fig. 5E), FOXP3^+^CD4^+^ Treg cells (Fig. 5F), Ki67 expression in CD4^+^ T cells (Fig. S5A) and in B220^+^ B cells (Fig. S5A). However, pembrolizumab modestly reduced serum anti-NP23 IgG1 (Fig. 5G) or anti-NP2 IgM (Fig. 5H) antibody titers. Thus, pembrolizumab modestly suppresses humoral immune response upon T-dependent immune challenge. Finally, we tested whether mouse anti-PD-1 antibody (29F.1A12™) may have similar impact on the immune responses in non-humanized mice. We immunized C57BL/6J WT mice and treated them with anti-mouse PD-1 antibody following the same scheme as we did in HuPD-H1 mice. Anti-PD-1 antibody had no effect on the frequency of B220^+^ B cells (Fig. S5C), CD4^+^ T cells (Fig. S5D), Fas^+^GL7^+^ GCB cells (Fig. 5I); however, it reduced the NP^+^IgG1^+^ GCB cells (Fig. 5J). It might slightly, but not significantly, increase CD138^+^ cells (Fig. 5K), but had no influence on IgG1 expression on CD138^+^ cells (Fig. 5L). Moreover, it did not affect FOXP3^+^CD4^+^ Treg cells (Fig. 5M), CXCR5^+^ICOS^+^CD4^+^ Tfh cells (Fig. 5N), Ki67 expression in B220^+^ B cells (Fig. S5E) and CD4^+^ T cells (Fig. S5F). Similar to our humanized mouse data, anti-mouse PD-1 modestly reduced serum anti-NP23 IgG, IgG1 and anti-NP2 IgG antibody titers. In summary, PD-1 inhibition has mild suppressive effects on the humoral immune response in peptide immunization model.

**Figure 5.**
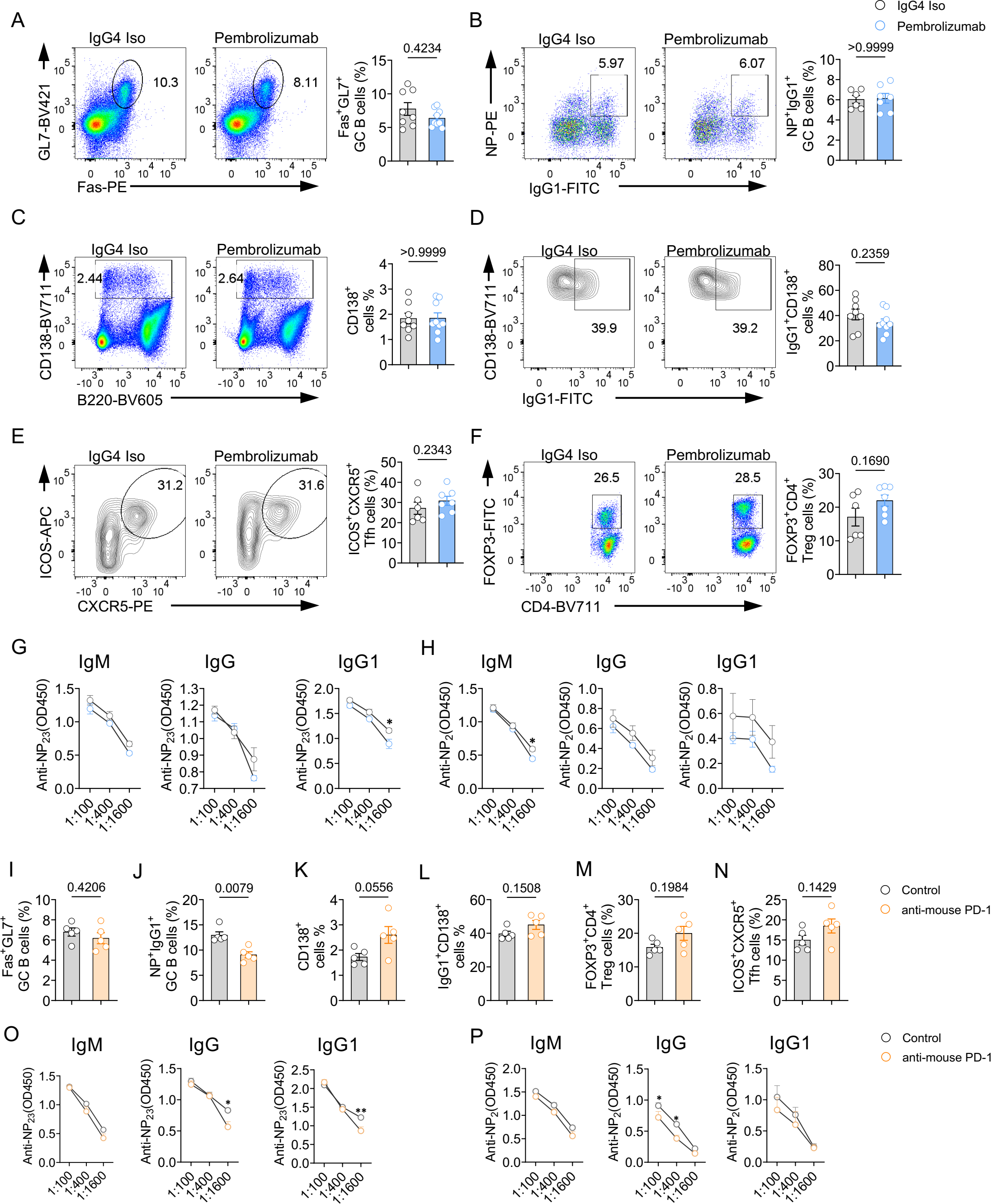
Blockade of PD-1 modestly reduces B cell response in NP-OVA immunization model. Mice were immunized with NP-OVA/Alum, pembrolizumab or IgG4 isotype control were given every 3 days from the beginning, and the mice were analyzed on Day 10. (A) Representative flow plot of Fas and GL7 expression from spleen, and the frequency of Fas^+^GL7^+^ GCBs was summarized on the right. (B) IgG1 and NP expressions on the GCBs were examined in spleen, and the frequency of NP^+^IgG1^+^ GCB cells was summarized on the right. (C) CD138 expression from spleen was examined, and the frequency of CD138^+^ cells was summarized on the right. (D) Representative flow plot of IgG1 expression on CD138^+^ cells from spleen, and the frequency of IgG1^+^CD138^+^ cells was summarized on the right. (E) Representative flow plot of ICOS and CXCR5 expression on CD4^+^ T cells from spleen, and the frequency of Tfh cells (CXCR5^+^ICOS^+^CD4^+^ T cells) was summarized on the right. (F) Representative flow plot of FOXP3 and CD4 expression, and the frequency of Treg cells (FOXP3^+^CD4^+^ T cells) was summarized on the right. Anti-NP23 (G) or anti-NP2 antibody(H) titer in the sera was measured by ELISA. (I-P) 8-12 weeks old C57BL/6 were immunized with NP-OVA/Alum, anti-mouse PD-1 or isotype control were given every 3 days from the beginning, and the mice were analyzed on Day 10. Summary of the frequency of GCB cells (I), NP^+^IgG1^+^ GCB cells (J), CD138^+^ cells (K), IgG1^+^CD138^+^ cells (L), FOXP3^+^CD4^+^ T cells (M) and Tfh cells (N). Anti-NP23 (O) and anti-NP2 (P) immunoglobulin level in the sera was measured by ELISA. Data in graphs represent mean ± SEM. Two-way ANOVA was used in G, H, O and P, otherwise, student’s t-test was used.

## Discussion

In this study, we examined the effects of FDA-approved PD-1 and PD-L1 inhibitors across multiple immune-mediated disease models using humanized PD-1/PD-L1 mice. The effects of PD-1/PD-L1 inhibition differed markedly according to the underlying immune mechanism. Pembrolizumab exacerbated disease in the T cell transfer colitis model, demonstrating that PD-1 blockade can enhance T cell-mediated immunopathology in this model, consistent with previous observations^17,18^. In contrast, pembrolizumab did not worsen antigen-induced arthritis, and neither pembrolizumab nor atezolizumab increased disease severity in K/BxN serum-transfer arthritis. Unexpectedly, pembrolizumab instead suppressed B cell responses and autoantibody production in the bm12 transfer GvHD model and modestly reduced antigen-specific antibody responses following NP-OVA immunization. Together, these findings indicate that PD-1 pathway blockade does not uniformly enhance autoimmunity but instead has context-dependent effects on cellular and humoral immune responses.

This context dependence may be particularly important for modeling inflammatory arthritis associated with immune checkpoint inhibitor (i.e., IA-irAE). Clinical studies from our group and others indicate that IA-irAE differs immunologically from conventional rheumatoid arthritis, with prominent T cell activation, particularly cytotoxic CD8 T cells, and relatively limited autoantibody responses^9,10,31,32^. Our recent work further implicated cytokine-supported T cell activation, including IL-6, IL-12 and IFN-α signaling in IA-irAE^10^. In contrast, commonly used arthritis models reproduce only selected components of human disease. K/BxN serum-transfer arthritis bypasses adaptive immune priming and models the innate effector phase triggered by pathogenic antibodies. The lack of an effect of PD-1 or PD-L1 blockade in this model therefore suggests that checkpoint inhibition alone does not substantially amplify this antibody-driven effector pathway. The increase in Tregs and Tfr frequencies raises the possibility that enhanced regulatory responses may counterbalance the increased T cell activation induced by PD-1 blockade, although the functional consequences of these changes remain to be determined. Our data is consistent with previous literatures that PD-1 inhibition can promote Treg differentiation and suppressive activities under certain conditions^33–35^. Models that more closely reproduce the pathogenic T cell states and environmental milieu observed in patients may therefore be required.

Perhaps the most unexpected finding of this study was that PD-1 blockade suppressed, rather than enhanced, T-dependent humoral immunity, challenging the conventional view that immune checkpoint inhibition broadly potentiates adaptive immune responses. In the bm12 transfer-induced GvHD model, pembrolizumab reduced GC B cells, plasmablast/plasma-cell responses, and serum anti-dsDNA and anti-chromatin autoantibodies. A similar, although more modest, reduction in antigen-specific antibody responses was observed after NP-OVA immunization. These observations are consistent with emerging evidence that PD-1 signaling has complex roles in humoral immunity. Genetic PD-1 deficiency in humans and mice impairs memory B cell development and antibody responses, and PD-1 signaling has been implicated in GC B cell survival and long-lived plasma-cell formation^36^. Likewise, PD-L1 expression within GC can promote humoral immunity by restricting Tfr cell differentiation^37^. Clinical vaccination studies also suggest that checkpoint inhibition does not uniformly enhance antibody responses and may alter their quality^6^. We have reported that IA-irAE patients may have modestly reduced autoantibody signatures compared to healthy donors^10^. Thus, disruption of the PD-1 pathway may enhance selected T cell responses while simultaneously impairing certain aspects of T-dependent humoral immunity.

The effects of PD-1 and PD-L1 blockade were also not identical. Pembrolizumab produced a clear suppression of the humoral response in the bm12 model, whereas atezolizumab caused only modest changes in autoantibody levels without comparable alterations in GC or plasma cell populations. The weaker effect of atezolizumab is unlikely to reflect species-restricted target recognition, because atezolizumab efficiently binds and blocks both human and murine PD-L1^38^. Our experiments were not designed to determine the basis of this difference, and PD-1 and PD-L1 blockade were not evaluated symmetrically across all models. Therefore, additional studies will be needed to determine whether the different phenotypes reflect distinct biological consequences of targeting PD-1 versus PD-L1, differences in antibody properties, or model-specific effects. Similarly, the cellular mechanism by which PD-1 blockade suppresses the humoral response in the bm12 model remains unresolved, particularly how changes in the donor T cell compartment influence host B cell responses.

There are several limitations in our study. First, our mice contain humanized PD-1 and PD-L1 molecules but do not possess a humanized immune system; Second, most experiments were performed in the absence of tumors, whereas clinical irAEs develop in cancer patients receiving ICI therapy; Third, clinical antibodies may interact differently with the murine Fc receptor system. Finally, the present study primarily defines the phenotypic consequences of ICI and does not establish the cellular mechanisms responsible for the suppression of humoral immunity.

In summary, our study demonstrates that PD-1 pathway blockade has divergent effects across immune-mediated disease models. It can enhance T-cell-mediated inflammation while failing to exacerbate conventional arthritis models and, in some settings, suppressing humoral immunity. This mechanistic context dependence may help explain why conventional autoimmune models have difficulty reproducing systemic irAEs and emphasizes the need to develop irAE models that more closely reflect the pathogenic immune mechanisms observed in patients.

## Figure legends

**Supplemental Figure 1.**
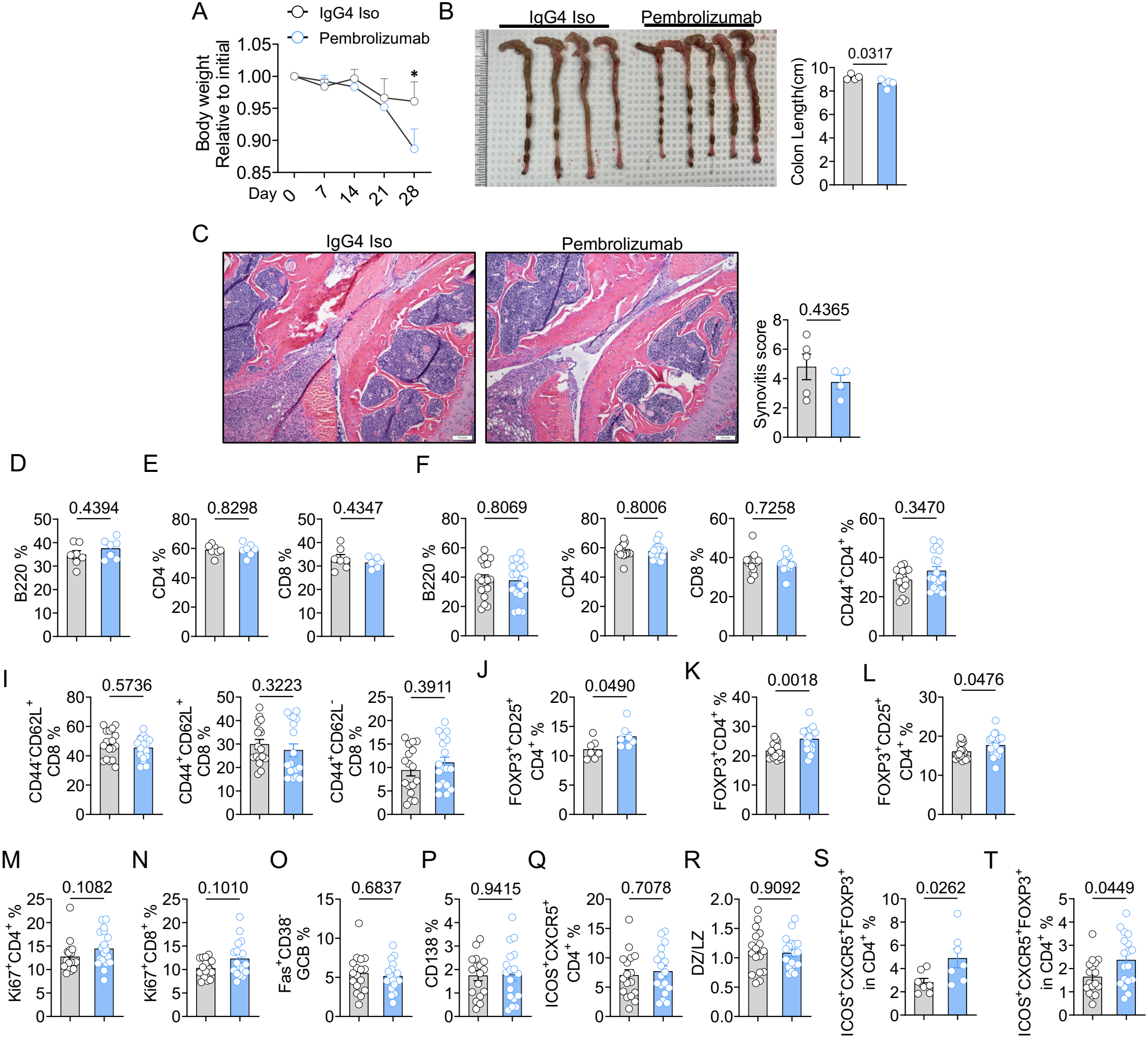
Pembrolizumab treatment does not significantly impact the development of arthritis in AIA mouse model. (A) Body weight (relative to initial) curve of the mice treated with either pembrolizumab or IgG4 isotype control. (B) Images of the colon from pembrolizumab or IgG4 isotype control treat mice, the colon length was summarized on the right. (C) H&E staining of femur-tibial joint treated with either pembrolizumab or IgG4 isotype control in AIA mice, and synovitis was scored and shown on the right. (D) Summary of the frequency of B220^+^ B cells. (E) Summary of the frequency of CD4^+^ and CD8^+^ T cells. Summary of the frequency of B220^+^ B cells (F), CD4^+^ T cells (G), CD8^+^ T cells (H) in iLN. (H) Summary of CD44^+^CD62L^−^ CD4^+^ T cells. (I) Summaries of the percentage of CD44^−^CD62L^+^CD8^+^, CD44^+^CD62L^+^CD8^+^ and CD44^+^CD62L^−^CD8^+^ T cells in the iLN. (J) Summary of the frequency of CD25^+^FOXP3^+^CD4^+^ T cells from spleen. Summaries of the percentage of FOXP3^+^CD4^+^ T cells (K), FOXP3^+^CD25^+^CD4^+^ T cells (L) from iLN. Ki67 expression was measured in CD4 (M) and CD8 (N) T cells from iLN. (M) Summaries of the percentage of germinal center B cells (GCBs, CD38^−^Fas^+^, O), CD138^+^ cells (P), Tfh cells (ICOS^+^CXCR5^+^CD4^+^ T cells, Q) and the ratio of DZ (CD86^lo^CXCR4^hi^) to LZ (CD86^hi^CXCR4^lo^) (R) from inguinal lymph node (iLN). Summaries of ICOS^+^CXCR5^+^FOXP3^+^ CD4^+^ Tfr cells in spleen (S) or iLN (T). Data in graphs represent mean ± SEM. Student’s t-test was used.

**Supplemental Figure 2.**
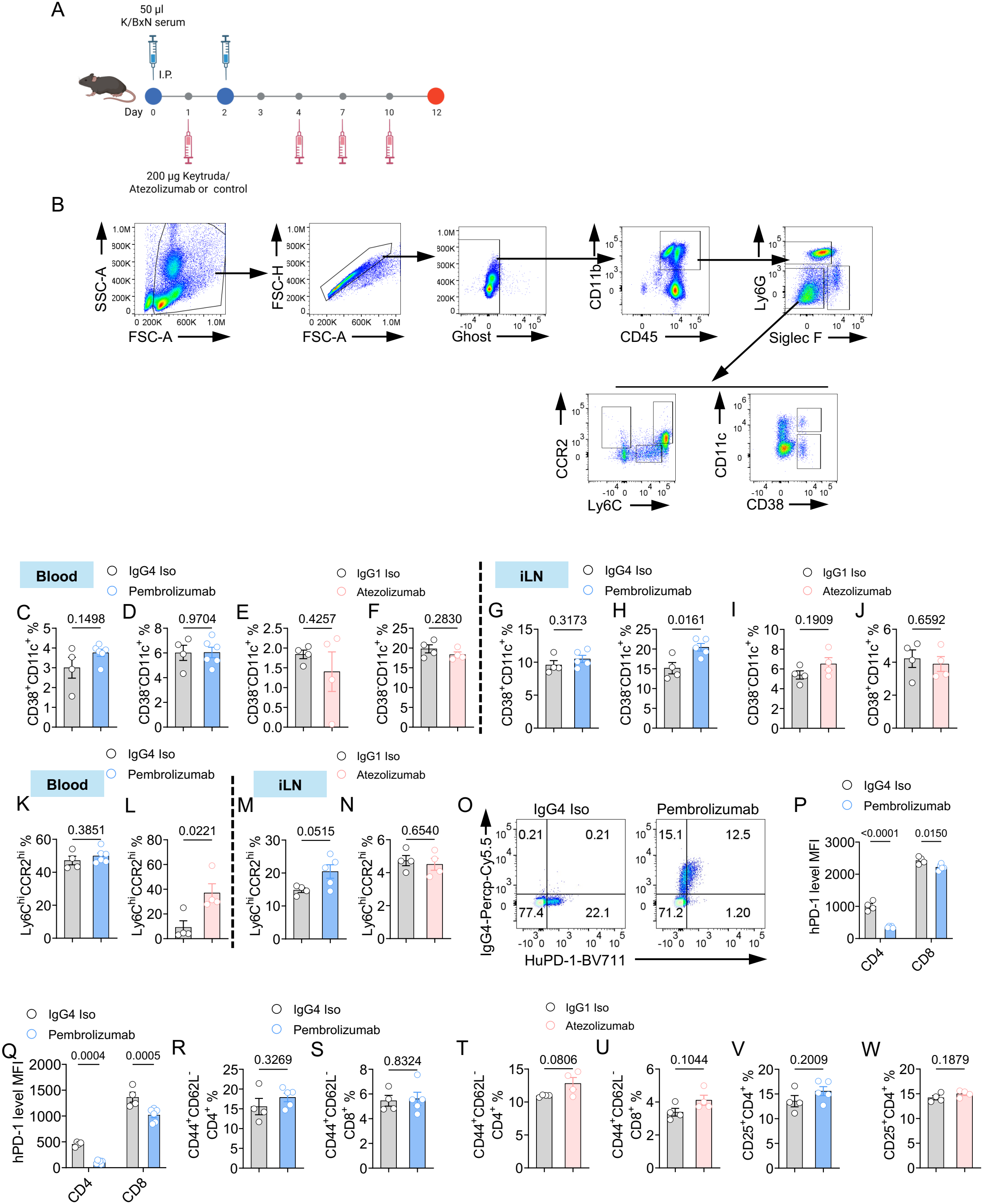
Blockade of PD-1/PD-L1 in HuPD-H1 mice does not significantly affect the development of arthritis in STIA model. (A) The scheme of induction of STIA and the administration of pembrolizumab (Keytruda) or atezolizumab. (B) The gating strategy for myeloid cells. Summary of the frequency of CD38^+^C11c^+^ (C), CD38^−^CD11c^+^ (D) in the blood from pembrolizumab or IgG4 isotype control treated mice. Summary of the frequency of CD38^+^C11c^+^ (E), CD38^−^CD11c^+^ (F) in the blood from atezolizumab or IgG1 isotype control treated mice. Summary of the frequency of CD38^+^C11c^+^ (G), CD38^−^CD11c^+^ (H) in the iLN from pembrolizumab or IgG4 isotype control treated mice. Summary of the frequency of CD38^+^C11c^+^ (I), CD38^−^CD11c^+^ (J) in the iLN from atezolizumab or IgG1 isotype control treated mice. Summary of the frequency of Ly6C^hi^CCR2^hi^ in the blood from pembrolizumab (K) or atezolizumab (L) treated mice. Summary of the frequency of Ly6C^hi^CCR2^hi^ in the iLN from pembrolizumab (M) or atezolizumab (N) treated mice. (O) Representative flow plot of IgG4 expression on HuPD-1 expression after pembrolizumab or IgG4 isotype control treated CD4+ T cells. MFI of human PD-1 expression on CD4^+^ or CD8^+^ T cells in the spleen (P) or blood (Q) from pembrolizumab or IgG4 isotype control treated mice. Summary of the frequency of CD44^+^CD62L^−^CD4^+^ T cells (R), CD44^+^CD62L^−^CD8^+^ T cells (S) in the iLN from pembrolizumab or IgG4 isotype control treated mice. Summary of the frequency of CD44^+^CD62L^−^CD4^+^ T cells (T), CD44^+^CD62L^−^CD8^+^ T cells (U) in the iLN from atezolizumab or IgG1 isotype control treated mice. Summary of CD25^+^CD4^+^ T cells from pembrolizumab (V) or atezolizumab (W) treated mice. Data in graphs represent mean ± SEM. Two-way ANOVA was used in, P and Q, otherwise, student’s t-test was used.

**Supplemental Figure 3.**
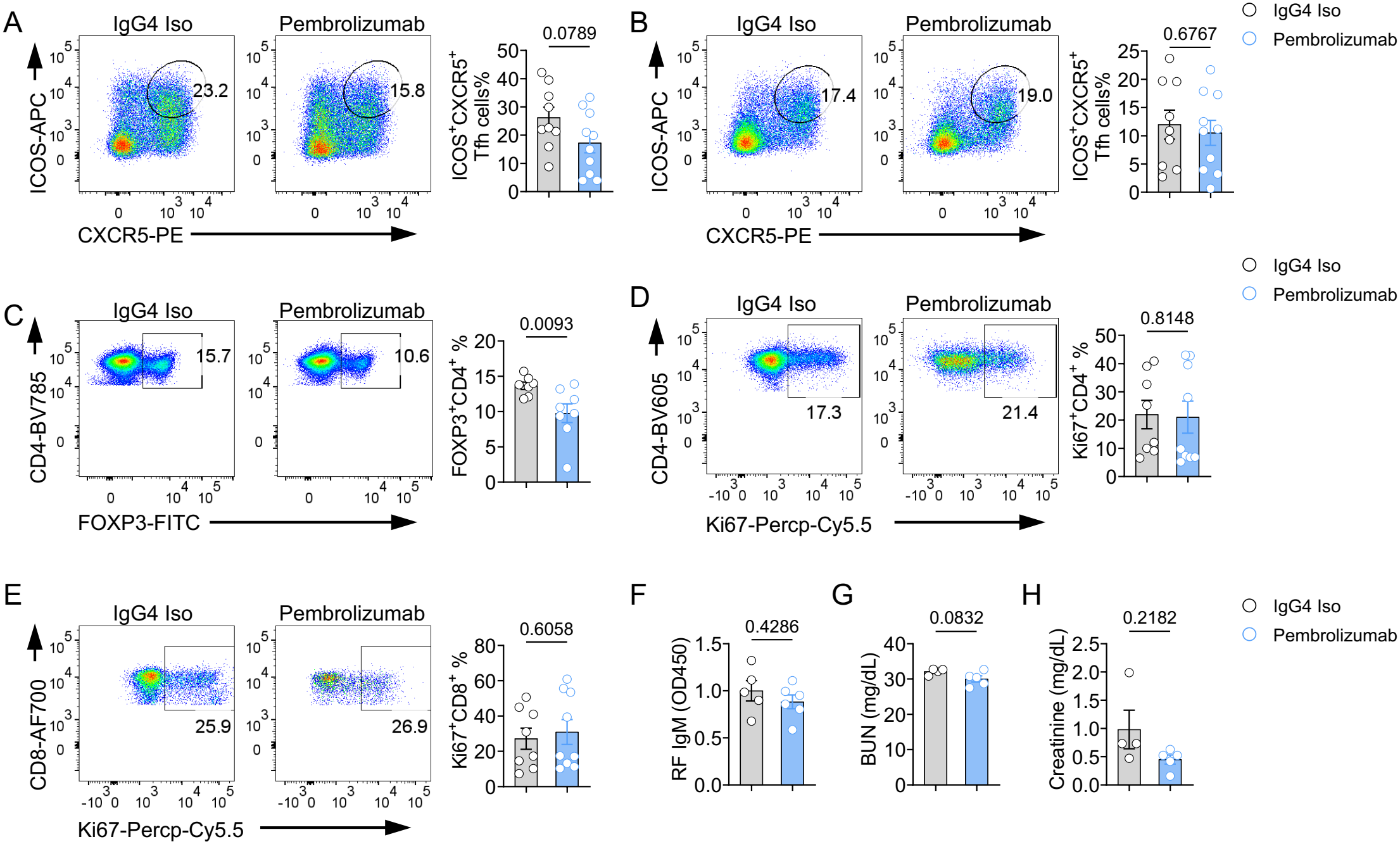
Blockade of PD-1 in HuPD-H1 mice significantly attenuates B cell responses in bm12 transfer-induced GvHD model. Representative flow plot of ICOS and CXCR5 expression on CD4^+^ T cells from spleen (A) or mLN (B), and the frequency of Tfh cells (CXCR5^+^ICOS^+^CD4^+^ T cells) was summarized on the right. (C) Representative flow plot of FOXP3 and CD4 expression in spleen and the summary of the percentage of FOXP3^+^ CD4^+^ T cells on the right. Representative flow plot of Ki67 expression in CD4^+^ T cells (D) and CD8^+^ T cells (E) from the spleen, and the frequency was summarized on the right. Rheumatoid factor (RF, F) antibody, BUN (G) or Creatine (H) level in the serum was measured. Data in graphs represent mean ± SEM. Student’s t-test was used.

**Supplemental Figure 4.**
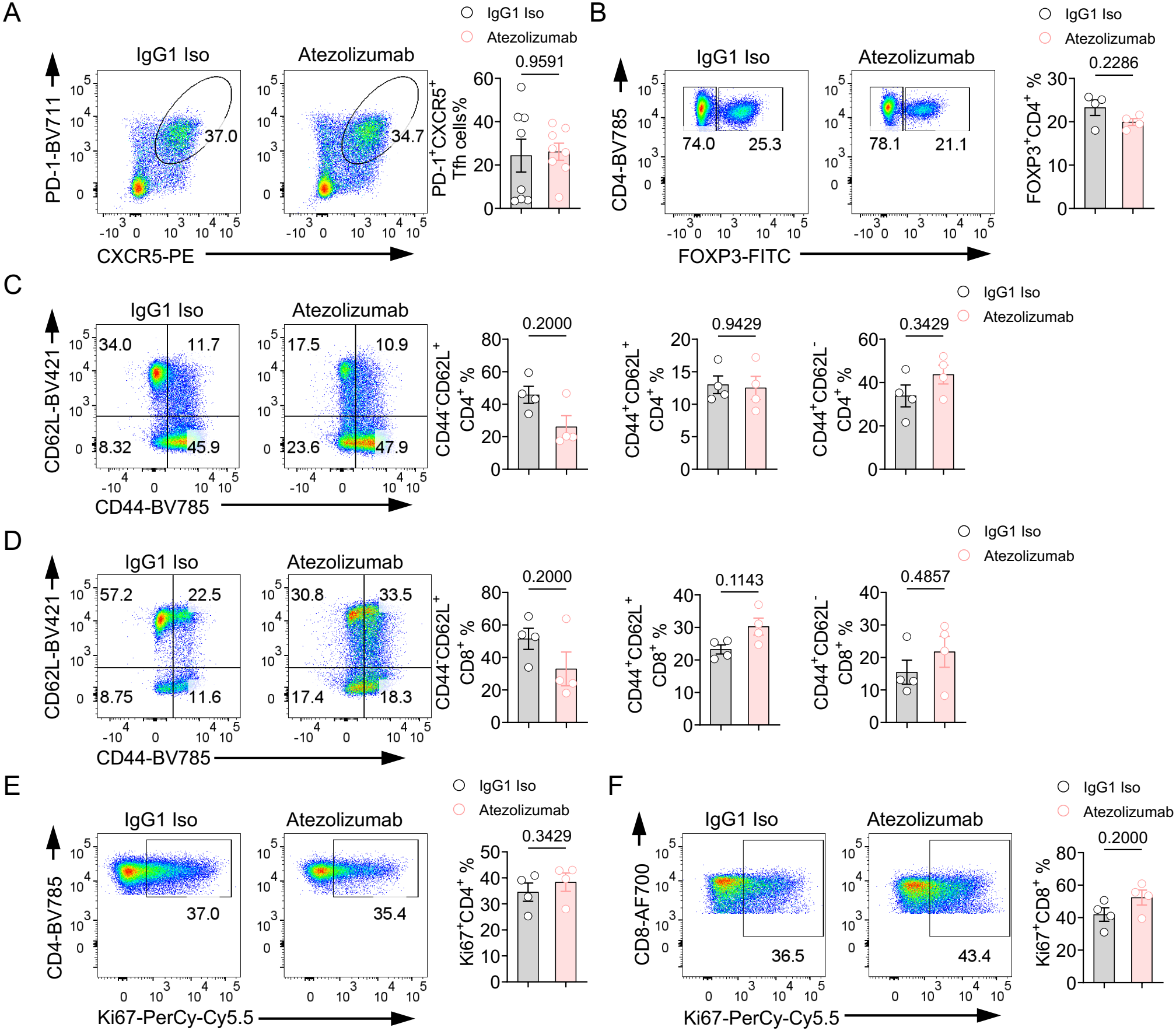
Blockade of PD-L1 in HuPD-H1 mice modestly reduces B cell responses in bm12 transfer-induced GvHD model. (A) Representative flow plot of PD-1 and CXCR5 expression on CD4^+^ T cells from spleen, and the frequency of Tfh cells (CXCR5^+^PD-1^+^CD4^+^ T cells) was summarized on the right. (B) Representative flow plot of FOXP3 expression on CD4^+^ T cells from spleen, and the frequency of Treg cells (FOXP3^+^CD4^+^ T cells) was summarized on the right. (C) Representative flow plot of CD44 and CD62L expression on CD4^+^ T cells from the spleen of the mice. Right, summary of CD44^−^ CD62L^+^CD4^+^, CD44^+^CD62L^+^ CD4^+^ or CD44^+^CD62L^−^ CD4^+^ T cells. (D) Representative flow plot of CD44 and CD62L expression on CD8^+^ T cells from the spleen of the mice. Right, summary of CD44^−^ CD62L^+^CD8^+^, CD44^+^CD62L^+^ CD8^+^ or CD44^+^CD62L^−^CD8^+^ T cells. Representative flow plot of Ki67 expression in CD4^+^ T cells (E) and CD8^+^ T cells (F) from the spleen, and the frequency was summarized on the right. Data in graphs represent mean ± SEM. Student’s t-test was used.

**Supplemental Figure 5.**
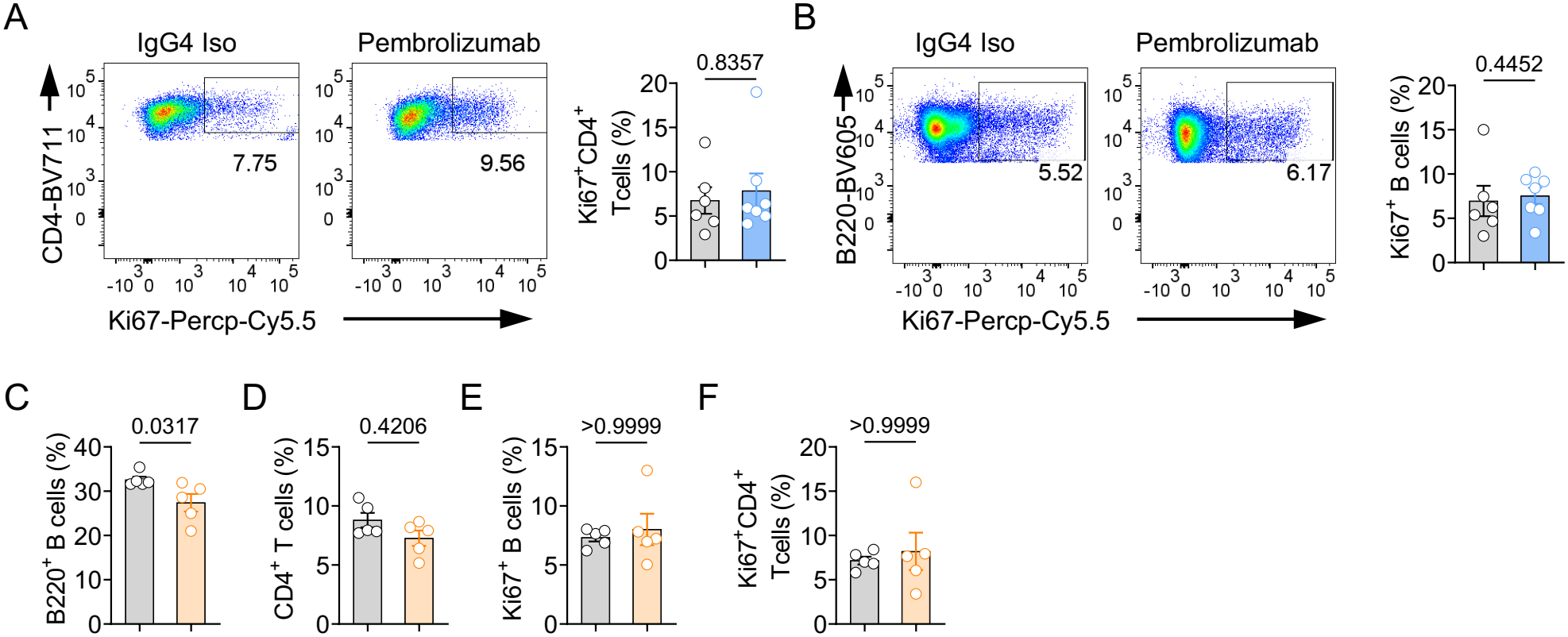
Blockade of PD-1 trends to alleviate the immune response in NP-OVA immunization model. Representative flow plot of Ki67 expression in CD4^+^ T cells (A) and B220^+^ B cells cells (B) from the spleen of pembrolizumab or IgG4 isotype control treated mice, and the frequency was summarized on the right. Summary of the frequency of B220^+^ B cells (C), CD4^+^ T cells (D), Ki67^+^ B cells (E) or Ki67^+^ CD4^+^ T cells (F). Data in graphs represent mean ± SEM. Student’s t-test was used.

## Acknowledgements

We thank the histology core facility at Mayo Clinic Arizona for their excellent service. We thank Dr. Naomi Gades for her input. We acknowledge the NIH (grants R01 AI 162678 and R01 AR077518), Arthritis National Research Foundation and The Mary E. and Mary A. Davis Initiative in Rheumatoid Arthritis Research for supporting this work in H.Z.’s laboratory.

## Author contributions

X.Z. and H.Z. conceived the project, designed the research, interpreted the data and wrote the manuscript. X.Z., Z.Z. and Y.L. prepared the materials and carried out the experiments. Y.L. managed the mouse colony. H.K., HJ.J.W., H.D. provided humanized mouse models and critical reagents.

